# How independent repair changes the distribution of damage across loci in an asexual population

**DOI:** 10.64898/2026.12.14.773987

**Authors:** Ben Hardisty

## Abstract

If each damaged locus is repaired independently, does damage at one locus predict damage at another? We study a constant-size haploid asexual population with equivalent loci. Each death creates a vacancy for one offspring. Offspring inherit existing damage and can acquire new damage independently at each undamaged locus at birth. Each additional damaged locus reduces reproduction and increases mortality by fixed multiplicative factors. Repair occurs independently at each damaged locus between births. Without repair, an equilibrium containing damage-free individuals exists exactly when the per-locus damage probability is below a critical value. At this equilibrium, locus states are independent and the damage count is binomial. With positive repair, every equilibrium contains damage-free individuals, even above this threshold. At low damage input, repair reduces the equilibrium frequency of individuals with any fixed positive number of damaged loci. To leading order, the ratio of this frequency with and without repair is independent of the total number of loci. Yet for any fixed positive repair rate and sufficiently low damage input, two specified loci are damaged together more often than their marginal frequencies predict. This positive pairwise linkage disequilibrium gives the damage count greater variance than a binomial count with the same mean. An exact decomposition identifies how offspring that acquire both lesions in one birth contribute to the association by bypassing the opportunity for repair between acquisitions.

**MSC Classification:** 92D10, 92D15, 92D25, 37N25

## 1 Introduction

A population can remain the same size while its members turn over rapidly or slowly. That distinction matters for damage: each replacement gives an offspring an opportunity to acquire new lesions, while the time between replacements gives existing lesions an opportunity to be repaired. Two populations with the same size and the same per-locus probability of new damage at birth can therefore produce newly damaged offspring at different rates. We ask how this balance determines the fraction of individuals carrying damage at several loci. In particular, if repair acts independently at each locus, when does observing damage at one locus tell us something about damage at another?

We use a binary state at each locus to represent a deleterious condition that persists until repaired and can be transmitted at reproduction. DNA lesions can persist and segregate into descendants over several cell divisions in experimental systems and in normal human tissues (Aitken et al. 2020; Spencer Chapman et al. 2025), and repair pathways can remove lesions within cells (Lindahl 1993; Chatterjee and Walker 2017). We idealize transmission by letting an offspring inherit its parent’s damaged states. This assumption abstracts from strand segregation, lesion bypass and the formation of a stable sequence mutation.

Classical mutation–selection theory relates the equilibrium reduction in mean fitness to the input of deleterious mutations (Haldane 1937; Crow 1970; Bürger and Hofbauer 1994; Hermisson et al. 2002). Grouping individuals by their number of affected loci has a long history in multilocus models (Charlesworth 1990; Johnson 1999; Baake and Wagner 2001). Here reproductive contributions and death rates each depend on that number. Deaths determine how many offspring enter the population, while potential parents compete for the available sites. We ask how far births would fall short of deaths if a damage-free individual reproduced at its usual rate in a damage-free population and every other class retained its relative reproductive rate. This mean shortfall is the demographic load (Section 2.3).

A single locus illustrates why the timing of these events enters the equilibrium calculation. Let *U* denote the probability of new damage per undamaged locus at birth, *ν* the repair rate per damaged locus in scaled time, and *x* the frequency of damaged individuals. Measure time in units of the inverse potential reproduction rate of a damage-free individual. In a damage-free population births replace deaths at rate *ε* per individual, so new damage initially enters at rate *εU*. When damaged individuals are rare, their excess mortality over reproduction is *λ* per individual and repair removes damage at rate *ν*. At equilibrium these gains and losses give *x* = *εU/*(*λ* + *ν*) + *O*(*U* ^2^). Section 2 derives this balance from the event rates. Weighting *x* by the demographic disadvantage *λ* gives

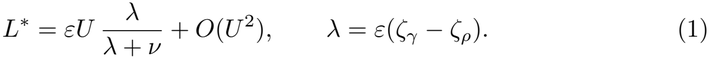

Here *ε* is the ratio of the damage-free death rate to the potential reproduction rate. One damaged locus multiplies potential reproduction by *ζ*_*ρ*_ and mortality by *ζ*_*γ*_. The same leading demographic load occurs in the earlier model allowing at most one additional lesion per birth (Hardisty 2026). An offspring born with two damaged loci after acquiring new damage at birth can have a parent with one damaged locus or none. The frequency of individuals with one damaged locus alone cannot determine the relative contributions of these two sources.

Without repair, the number of damaged loci at equilibrium is exactly binomial whenever damage-free individuals persist. In the many-locus limit this gives a Poisson distribution, familiar from mutation–selection models with multiplicative effects (Kimura and Maruyama 1966; Haigh 1978). With repair, we compare the frequency of individuals carrying *k* damaged loci to the frequency in the same population without repair. Write *E*_*k*_ for the ratio of the leading coefficients of the class-*k* equilibrium frequency with and without repair as *U* → 0. A lineage that accumulates one damaged locus at each of *k* births passes through every intermediate class. An offspring that acquires several at once can have a parent with far fewer than *k* − 1 damaged loci. We show that these possibilities give the bounds

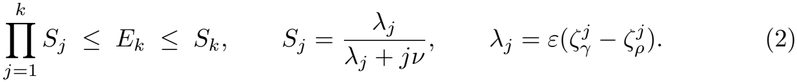

Consider offspring born with *k* damaged loci that acquired at least one of them at birth. Their parents have fewer than *k* damaged loci. At leading order without repair, the damage count of the parent has a Binomial(*k, ζ*_*ρ*_*/ζ*_*γ*_) distribution conditioned to be less than *k*. The recursion for *E*_*k*_ weights each parental class by its probability under this distribution. Both the distribution and *E*_*k*_ are the same for all *n* ≥ *k*. Like back mutation, repair changes the locus state from 1 to 0. In the continuous-time Crow–Kimura model with additive Malthusian fitness and independent forward and reverse mutation at equivalent loci, the mutation–selection operator is a sum of single-locus operators. The product of their leading eigenvectors gives a product equilibrium (Baake and Wagner 2001). Here offspring acquire damage at birth, whereas living individuals repair it between births. At the locally stable equilibrium for fixed *ν >* 0 and sufficiently small *U >* 0, two damage states show positive pairwise linkage disequilibrium. Their joint frequency exceeds the product of their marginal frequencies (Slatkin 2008).

## 2 Birth, death, and repair at multiple loci

We assume well-mixed death–birth replacement in a compartment with *N* occupied sites (Kaveh et al. 2015). A death opens a vacancy, which the offspring of a surviving individual immediately fills on the timescale of mortality and repair. In mouse epidermis, for example, loss of a basal stem cell by differentiation was followed by division of a neighbor (Mesa et al. 2018). This observation motivates the order of events. In the model, loss occurs by death and all survivors compete for the vacancy. The calculation below uses the deterministic, large-population approximation to these events.

### 2.1 Locus states, damage classes, and demographic rates

Individuals reproduce asexually and carry one copy of each of *n* loci. Each locus is either undamaged (0) or damaged (1), and the vector recording these states in locus order is the damage configuration

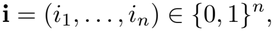

with the number of damaged loci given by

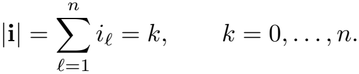

Let *g*_**i**_(*τ*) denote the frequency of configuration **i**, and define the aggregate damage-class frequencies

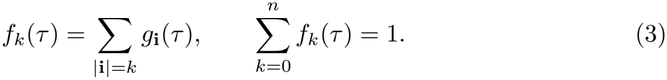

Let *ρ*_*k*_ denote the potential per-capita reproduction rate of an individual with *k* damaged loci and *γ*_*k*_ its per-capita death rate, both per unit physical time. We assume identical effects at each locus, so each additional damaged locus multiplies potential reproduction by *ζ*_*ρ*_ and mortality by *ζ*_*γ*_. Thus

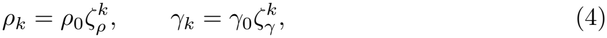

where

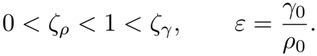

The parameter *ε* is dimensionless. With time measured in units of 1*/ρ*_0_, the death rate of a damage-free individual is *γ*_0_*/ρ*_0_ = *ε*. The potential reproduction rate *ρ*_0_ sets the reference unit of time. Deaths determine when actual births occur.

### 2.2 Replacement, inheritance, and repair

Use *τ* = *ρ*_0_*t* and write the population means of relative potential reproduction and relative mortality as

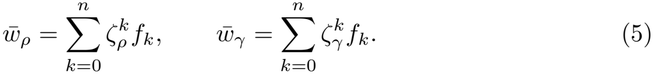

In physical time, class *i* contributes *Nγ*_*i*_*f*_*i*_ deaths per unit time, so the population produces vacancies at total rate 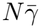, with 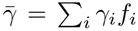. To fill a vacancy, sample a parent from the survivors with probability proportional to its potential reproduction rate. In the large-population approximation the fraction of replacements supplied by class *j* is 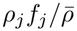, where 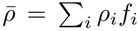. The common rate scale *ρ*_0_ cancels from this fraction, since 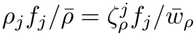. Removing the individual that just died changes this fraction by order 1*/N* for fixed class rates. Multiplying the vacancy rate by the parental fraction and dividing by *N* gives the contribution of class-*j* parents per population member, 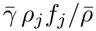. Thus the realized reproductive rate of an individual in that class is *R*(*f*)*ρ*_*j*_, where the replacement multiplier is

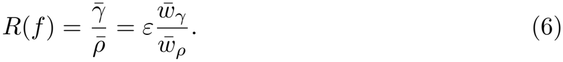

In an entirely damage-free population *R* = *ε*, and the realized birth and death rates are both *γ*_0_ in physical time. A birth and its associated death keep the number of individuals constant.

An offspring inherits its parent’s damaged loci. Each of the remaining *n* − *j* loci independently acquires damage with probability *U* at this birth. The probability that a class-*j* parent produces a class-*k* offspring is therefore

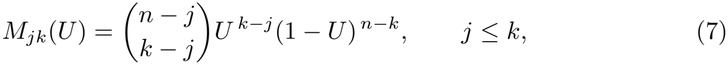

and *M*_*jk*_ = 0 for *k < j*. For each *j*, 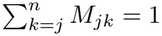.

Between births, each damaged locus is restored independently at rate *ν* per unit *τ*. For example, in a cell with damage at *A* and *B*, repair at *A* leaves only *B* damaged, and repair at *B* leaves only *A* damaged. Either event moves the cell from class 2 to class 1. Together they give the term −2*νf*_2_ in the class-2 equation and +2*νf*_2_ in the class-1 equation. More generally, an individual with *k* damaged loci has *k* possible repairs, each taking it to class *k* −1, for a total rate *kν*. Throughout, *n* ≥ 1, 0 ≤ *U* ≤ 1, *ν* ≥ 0, and *ρ*_0_, *γ*_0_ *>* 0.

### 2.3 Class frequencies and demographic load

Any two sets of *j* damaged loci have the same probability *M*_*jk*_ of producing a class-*k* offspring, the same death rate, and the same total repair rate. Summing over individuals with *j* damaged loci therefore gives closed equations for the class frequencies, for arbitrary initial frequencies of labeled states. If those initial frequencies are invariant under permutation of loci, this extra symmetry is also preserved.

The equation for *f*_*k*_ can now be obtained by counting events in physical time *t*. Write *η* = *ρ*_0_*ν* for the repair rate per damaged locus per unit *t*, and set *f*_*n*+1_ = 0. Births into class *k* occur when a vacancy is filled by an offspring with *k* damaged loci. Each such birth adds one member to the class, each class-*k* death removes one, and a repair transfers one member between adjacent classes. Dividing the rates of change in the class counts by the fixed number of sites gives the deterministic balance

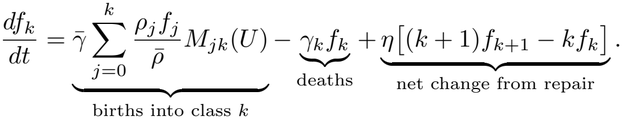

Using *τ* = *ρ*_0_*t* and substituting the class-specific rates from (4) gives

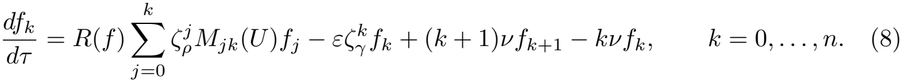

Dividing the equilibrium equations by *ε* shows that, for given *n, U, ζ*_*ρ*_, *ζ*_*γ*_, the physical rates enter the equilibrium frequencies only through *ν/ε* = *η/γ*_0_. This is the per-locus repair rate measured in units of the damage-free death rate. Changing *ρ*_0_ at fixed *η* and *γ*_0_ changes the time scale used to report rates. Let

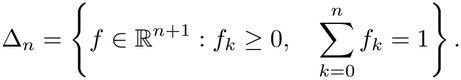

Summing (8) over *k*, using 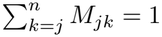, gives

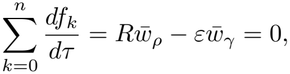

because each repair removes one individual from a class and adds that individual to the class below. Thus ∑_*k*_ *f*_*k*_ = 1 is preserved.

Nonnegativity is preserved as well. On any boundary face *f*_*k*_ = 0,

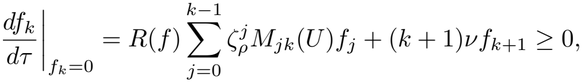

with the sum understood to be empty when *k* = 0. Hence the vector field is quasipositive on Δ_*n*_. Moreover,

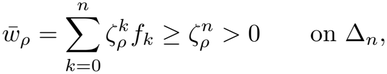

so the replacement multiplier *R*(*f*) is nonsingular there. Consequently, Δ_*n*_ is forward invariant, and for every initial condition *f* (0) ∈ Δ_*n*_ the system admits a unique global forward solution.

The class frequencies determine *R*(*f*) and thus the rate at which each parental class contributes births. The matrix *M*_*jk*_ describes the offspring at birth. The two repair terms in (8) describe changes during an individual’s lifetime. A repair in class *k* + 1 adds one individual to class *k*, and a repair in class *k* removes one individual from it. Each event reduces that individual’s damage count by one.

Continuous-time mutation–selection models express load as the difference between the maximum and mean Malthusian fitness (Bürger and Hofbauer 1994; Hermisson et al. 2002). To make the corresponding comparison here, hold the replacement multiplier at its damage-free value *R* = *ε*. Births and deaths then balance for a damage-free individual. In class *k*, the death rate exceeds the birth rate by *λ*_*k*_ per unit scaled time, counting every offspring of a class-*k* parent, including offspring that acquire new damage. Averaging this shortfall over the current class frequencies gives the demographic load

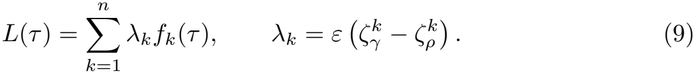

At the current class frequencies, fixing *R* = *ε* would give an instantaneous net growth rate of *−L*(*τ*) per individual per unit scaled time. At the realized multiplier *R*(*f*), the mean birth rate equals the mean death rate. The increase in the mean birth rate from the reference value is therefore

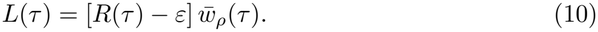

Indeed, 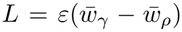, and (6) gives 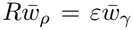. Thus *L* is the extra per-capita birth rate needed to balance deaths at the current class frequencies, measured relative to keeping the multiplier at its damage-free value (Hardisty 2026).

#### One-locus check

With *n* = 1 and *x* = *f*_1_, the only births into class 1 are offspring of damage-free parents acquiring a lesion and offspring of damaged parents inheriting it. Equation (8) becomes

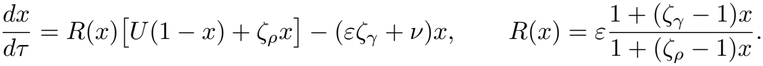

Near (*x, U*) = (0, 0) the right-hand side is *εU −* (*λ* + *ν*)*x* + *O*(*Ux* + *x*^2^), where *λ* = *ε*(*ζ*_*γ*_ *− ζ*_*ρ*_) *>* 0. Its derivative in *x* at the origin is *−*(*λ* + *ν*), so the local equilibrium is differentiable there, with slope *ε/*(*λ* + *ν*) in *U*. The right-hand side is analytic, giving *x*\* = *εU/*(*λ* + *ν*) + *O*(*U* ^2^). Since *L*\* = *λx*\*, this recovers (1) directly. For *n ≥* 2, the sum in (8) retains the additional parental classes that can contribute to the same offspring class.

## 3 Equilibria without repair

We first determine when an equilibrium contains damage-free individuals 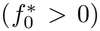. Set *ν* = 0 and define

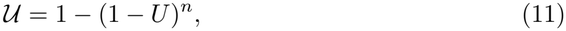

the probability that reproduction by a damage-free individual produces at least one newly damaged locus. Proposition 1 gives the threshold for loss of the damage-free class, a finite-locus counterpart of an error threshold in mutation–selection theory (Hermisson et al. 2002; Baake and Wagner 2001).

### Proposition 1

(Exact no-repair multilocus equilibrium) *Set ν* = 0. *An equilibrium with* 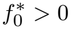 *exists if and only if*

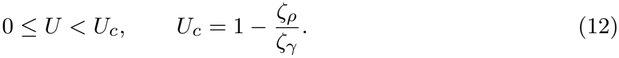

*There is exactly one equilibrium with* 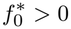 *in that range*.

*For these values of U, define*

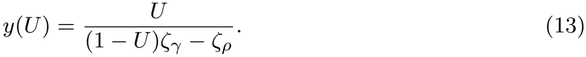

*Then*

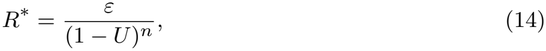

*and the equilibrium damage-class distribution is*

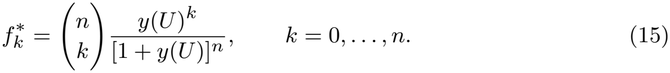

*The equilibrium demographic load satisfies the exact identities*

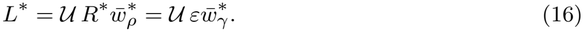

*At this equilibrium*, 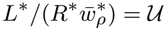. *This is a demographic form of Haldane’s principle (Haldane 1937*; *Bürger and Hofbauer 1994*; *Hardisty 2026). Measured per replacement birth, the load depends only on the damage probability of offspring of a damage-free parent. For comparison, the number of births with at least one newly damaged locus per population member per unit scaled time is*

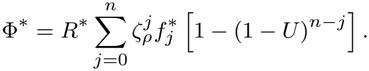

*For* 0 *< U < U*_*c*_, *this is strictly smaller than* 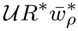 *because damaged parents have fewer undamaged loci. Equation* (16) *follows specifically from the equilibrium balance in class 0*.

*As U* ↑ *U*_*c*_, *y*(*U*) → ∞ *and* 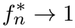.

*Proof* The class-0 equilibrium equation is

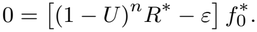

Since 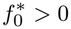,

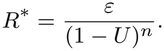

For 1 ≤ *k* ≤ *n*, the no-repair equilibrium equation can therefore be written as

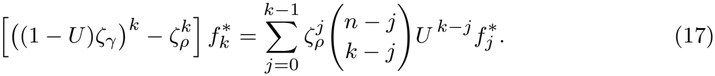

Now let

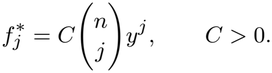

Using

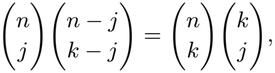

the right-hand side of (17) becomes

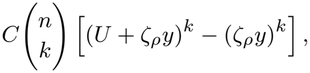

whereas the left-hand side becomes

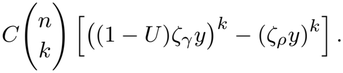

The two expressions agree for every *k* provided

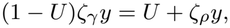

which gives (13). Normalization then yields *C* = (1+*y*)^*−n*^ and hence (15). It remains to verify that the constructed distribution is consistent with the replacement rule (6). From (15),

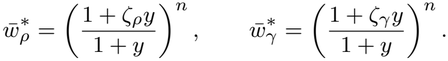

Hence

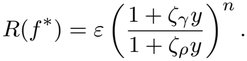

By (13),

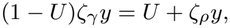

and therefore

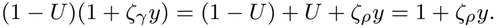

Thus

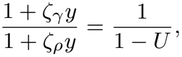

so

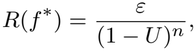

which agrees with the value obtained from the class-0 balance. Therefore the constructed distribution is a genuine equilibrium of the full nonlinear system.

For 0 *< U < U*_*c*_,

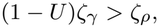

so *y >* 0 and all equilibrium frequencies are positive. Moreover, the coefficient multiplying 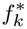 in (17) is positive for every *k*. The triangular system therefore determines each 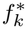 uniquely as a positive multiple of 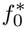, and normalization fixes 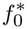 uniquely. At *U* = 0 the solution reduces to the damage-free state.

If *U* = 1, the class-0 equilibrium equation reduces to 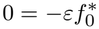, contradicting 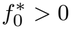. For *U*_*c*_ ≤ *U <* 1, the coefficient in the *k* = 1 equation is nonpositive, whereas its right-hand side is 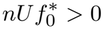. Hence no biologically admissible equilibrium with 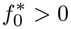 exists for *U* ≥ *U*_*c*_.

Finally,

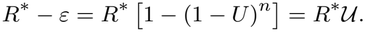

Substitution into the exact load identity (10), followed by 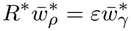, gives (16). Since the denominator of (13) tends to zero from above as *U* ↑ *U*_*c*_, *y* → ∞ and (15) gives 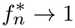. □

### Corollary 1

(Threshold in terms of the probability of any new damage) *Under the assumptions of Proposition 1, the threshold U*_*c*_ *in* (12) *is independent of n, whereas the corresponding critical probability that reproduction by a damage-free individual produces at least one newly damaged locus*,

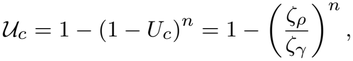

*increases with n and converges to one as n* → ∞. *The earlier model in which each birth adds at most one damaged site has the same threshold* 1 − (*ζ*_*ρ*_*/ζ*_*γ*_)^*n*^ *when expressed as the probability of any new damage in an offspring of a damage-free parent (Hardisty 2026)*.

### Corollary 2

(Exact product-measure equilibrium) *Under the assumptions of Proposition 1, let*

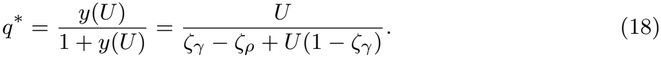

*Then the equilibrium distribution on the set of damage configurations* {0, 1}^*n*^ *is*

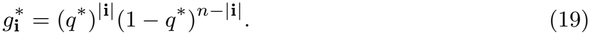

*Thus the n loci are independent and identically distributed Bernoulli*(*q*\*) *variables at equilibrium. In particular, the number of damaged loci in an individual sampled at equilibrium has distribution*

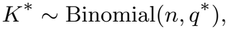

*and summing* (19) *over all configurations with* |**i**| = *k recovers* (15).

*Proof* Identify a configuration with its set *A* ⊆ {1, …, *n*} of damaged loci, and write 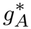 for its equilibrium frequency. If *B* is a target configuration with |*B*| = *k*, then in the absence of repair it can receive offspring only from states *A* ⊆ *B*. Its equilibrium balance is

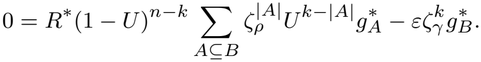

Using *R*\* = *ε*(1 − *U*)^*−n*^ from Proposition 1 and separating the term *A* = *B* gives

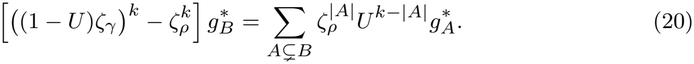

We prove by induction on *k* that

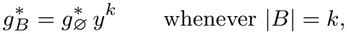

where *y* = *y*(*U*) is given by (13). The result is trivial for *k* = 0. Assuming it holds for all proper subsets of *B*, the right-hand side of (20) becomes

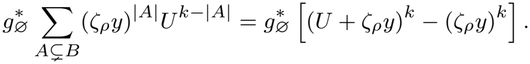

Since (13) implies

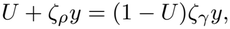

this is

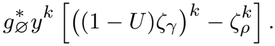

For *U < U*_*c*_ the bracket is positive, so 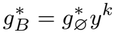.

Normalization over all 2^*n*^ configurations gives

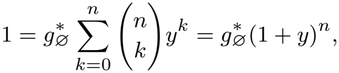

and hence

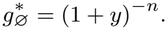

Therefore

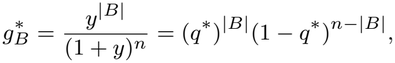

which is the product measure (19). Because summing these configuration frequencies by damage count gives (15), their population means of potential reproduction and mortality, and hence the replacement multiplier *R*, coincide with those already verified in Proposition 1. □

### Corollary 3

(Poisson limit) *Let n* → ∞ *and U* → 0 *with nU* → Θ *<* ∞. *Then, on the equilibrium with ν* = 0 *and* 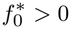,

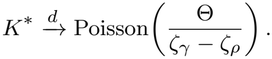

*As in the finite-n no-repair equilibrium, the dimensionless damage-free death rate ε cancels from the limiting mean*.

*Proof* From (18),

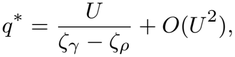

so

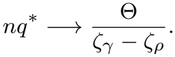

Since *K*\* ~ Binomial(*n, q*\*) by Corollary 2, the standard binomial–Poisson limit gives the result. □

### Probability of any new damage in the many-locus limit

The scaling *nU* → Θ fixes the expected number of newly damaged loci per reproduction by a damage-free individual, whereas the probability of at least one such event satisfies

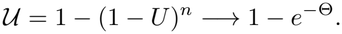

These quantities are distinct, as is the limiting equilibrium mean Θ*/*(*ζ*_*γ*_ − *ζ*_*ρ*_) in Corollary 3. Since 1 − *e*^*−*Θ^ *<* 1 whereas U_*c*_ → 1 by Corollary 1, the Poisson limit remains within the regime with 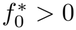 for every fixed finite Θ and all sufficiently large *n*.

#### Proposition 2

(Classification of the equilibria without repair) *Set ν* = 0 *and* 0 ≤ *U* ≤ 1. *For each k* = 0, …, *n, the face*

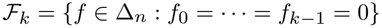

*is forward invariant*.

*If* 0 ≤ *U < U*_*c*_, *the class-frequency system has exactly n*+1 *equilibria f* ^[*k*]^, *one with lowest occupied class k for each k* = 0, …, *n. Writing*

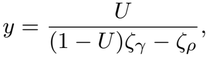

*these equilibria are*

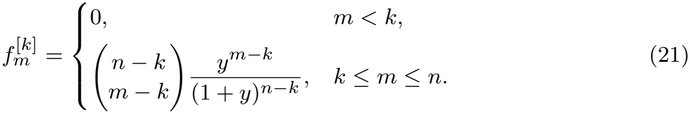

*The corresponding replacement multipliers are*

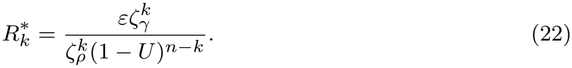

*For* 0 *< U < U*_*c*_, *the support of f* ^[*k*]^ *is exactly* {*k*, …, *n*}. *At U* = 0, *these equilibria reduce to the vertices e*_*k*_, *which are the only equilibria*.

*The case k* = 0 *recovers Proposition 1, while f* ^[*n*]^ = *e*_*n*_.

*For k* ≥ 1, *the eigenvalues transverse to* ℱ_*k*_ *at f* ^[*k*]^ *are*

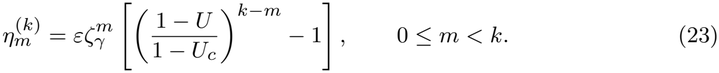

*They are strictly positive for U < U*_*c*_, *so every boundary equilibrium is unstable to perturbations introducing lower-damage classes*.

*For U*_*c*_ ≤ *U* ≤ 1, *the fully damaged state e*_*n*_ *is the unique equilibrium in* Δ_*n*_. *Its eigenvalues are given by* (23) *with k* = *n. Consequently, e*_*n*_ *is locally asymptotically stable for U > U*_*c*_ *and nonhyperbolic at U* = *U*_*c*_, *where all its eigenvalues vanish*.

*Proof* With *ν* = 0, an offspring has at least as many damaged loci as its parent, so every ℱ_*k*_ is forward invariant.

Fix *k < n* and restrict the dynamics to ℱ_*k*_. Set *d* = *n* − *k* and *g*_*s*_ = *f*_*k*+*s*_ for *s* = 0, …, *d*. Define the rescaled replacement multiplier

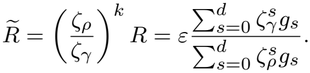

The restricted system is therefore the no-repair *d*-locus system under the positive time rescaling 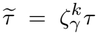. Since this time change leaves equilibria unchanged, Proposition 1 applies directly.

Proposition 1 therefore gives the unique equilibrium with *g*_0_ *>* 0 for *U < U*_*c*_. Its binomial formula yields (21), and the corresponding replacement multiplier yields (22). For *k* = *n*, the face consists only of *e*_*n*_, which is an equilibrium for every *U*.

To exclude additional equilibria, let *k* be the lowest occupied class of any equilibrium. For *U <* 1 and *k < n*, the class-*k* balance forces

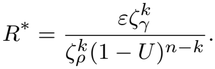

If *U*_*c*_ ≤ *U <* 1, the coefficient of 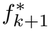 in its equilibrium equation is

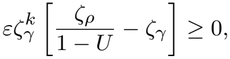

and births from class-*k* parents supply a strictly positive inflow into class *k* + 1. This is impossible. At *U* = 1, the balance of any lowest occupied class *k < n* gives 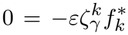, again a contradiction. Hence only *e*_*n*_ remains for *U* ≥ *U*_*c*_.

At *U* = 0, offspring acquire no new damage, so the equilibrium balance for each occupied class *m* requires

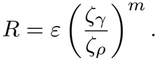

Since *ζ*_*γ*_ */ζ*_*ρ*_ *>* 1, this condition cannot hold for two distinct occupied classes. Thus every equilibrium at *U* = 0 is a vertex *e*_*k*_.

Finally, linearize at *f* ^[*k*]^. For every *m < k*, the equilibrium has 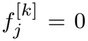 for all *j* ≤ *m*. Consequently, derivatives of the replacement multiplier contribute nothing to the class-*m* equation at first order. The linearized equations for classes *m < k* form a lower-triangular block, whose diagonal entries are

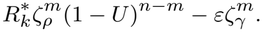

Substituting (22) and using *ζ*_*ρ*_*/ζ*_*γ*_ = 1 − *U*_*c*_ gives (23). The same calculation applies at *e*_*n*_ for every *U*, including *U* = 1.

For *U < U*_*c*_, these eigenvalues are positive whenever *m < k*. For *U > U*_*c*_, all eigenvalues at *e*_*n*_ are negative, making it a hyperbolic sink on Δ_*n*_. At *U* = *U*_*c*_, they all vanish. □

For *U < U*_*c*_, Proposition 2 shows that every equilibrium with 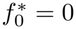 is transversely unstable. Global attraction of the equilibrium with 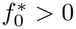 remains open. For *U > U*_*c*_, the fully damaged state *e*_*n*_ is the unique equilibrium and is locally asymptotically stable.

## 4 Effect of repair on equilibrium class frequencies

We now fix a repair rate and follow the equilibrium *f*\* (*U*) that equals the damage-free population at *U* = 0. In the proofs, an equilibrium branch means this family of solutions as *U* varies. We compare it with the no-repair equilibrium at the same *U*.

### 4.1 Equilibrium for small damage probabilities

At *U* = 0, the damage-free state

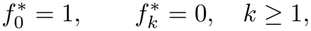

is an equilibrium for every finite repair rate *ν* ≥ 0. Recall from (9) that

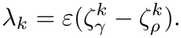

#### Proposition 3

(Leading equilibrium frequency of each class) *For fixed n <* ∞ *and finite ν* ≥ 0, *there is a locally unique equilibrium branch analytic in U near U* = 0. *Along this branch*,

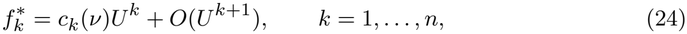

*with c*_0_(*v*) = 1 *and*

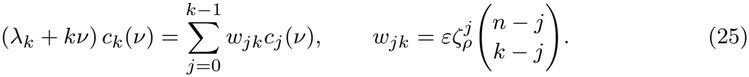

*Proof* On the simplex, write

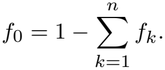

At *U* = 0, the Jacobian of the reduced vector field with respect to (*f*_1_, …, *f*_*n*_), evaluated at the damage-free equilibrium, is upper bidiagonal. Its diagonal entries are

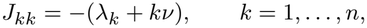

and its superdiagonal entries are

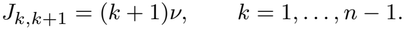

Since *λ*_*k*_ + *kν >* 0, every diagonal entry is strictly negative, so *J* is invertible. Since 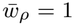 at the damage-free state and remains positive in a neighborhood of it, the steady-state map is analytic in (*f, U*) near (*f, U*) = ((1, 0, …, 0), 0). The implicit function theorem therefore gives a locally unique equilibrium branch analytic in *U*.

Write this branch as

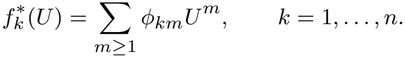

We show by induction on *m* that

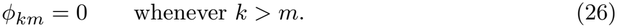

At order *U* ^*m*^, the equilibrium equations have the form

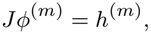

where *ϕ*^(*m*)^ = (*ϕ*_1*m*_, …, *ϕ*_*nm*_)^*T*^ and *h*^(*m*)^ depends only on coefficients of lower order in *U* and on the explicit dependence of the offspring probabilities *M* _*jk*_ (*U*) on *U*.

Assume inductively that *ϕ*_*jr*_ = 0 whenever *j > r* for all *r < m*. For births into class *k* from parents in class *j < k*,

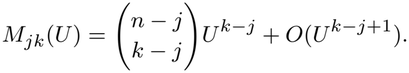

By the induction hypothesis, 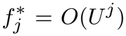 through order *m* − 1, so such a contribution has order at least

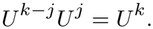

Hence no birth flux from a lower class contributes to the coefficient of *U* ^*m*^ when *k > m*.

The branch is analytic in *U* and *f*\*(0) is the damage-free state, so 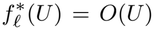 for every *l* ≥ 1 by analyticity alone. Since 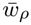 and 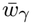 are smooth functions of *f* and both equal 1 at the damage-free state, it follows that *R*\* − *ε* = *O*(*U*). The corrections *R*\* − *ε* and *M*_*kk*_ (*U*) − 1 = *O*(*U*) in the same-class reproduction term multiply 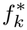, so their coefficient at order *U* ^*m*^ depends only on lower-order coefficients *ϕ*_*k r*_ with *r < m*, which vanish when *k > m* by the induction hypothesis. Likewise, multiplying a birth flux from class *j < k* by *R*\* − *ε* can only raise its order beyond *U* ^*k*^. Therefore

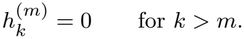

Because *J* is upper bidiagonal, backward substitution now gives

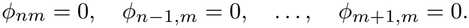

This proves (26). Consequently,

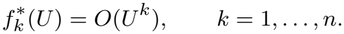

To obtain the leading coefficient, substitute 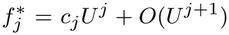 and 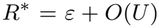 into the class-*k* equilibrium equation. For *j < k*,

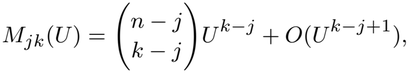

whereas the repair inflow 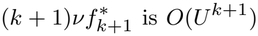. Collecting the terms of order *U* ^*k*^ gives (25). Because *c*_0_(*ν*) = 1, *w*_*jk*_ *>* 0, and *λ*_*k*_ + *kν >* 0, the recursion (25) implies inductively that *c*_*k*_ (*ν*) *>* 0 for every *k* ≥ 1. Hence, for sufficiently small *U >* 0, all 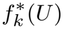 are positive and 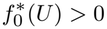, so the analytic branch lies in Δ_*n*_. □

#### Corollary 4

(Local stability at small damage input) *For fixed n <* ∞ *and finite ν* ≥ 0, *there exists U*_0_ *>* 0 *such that the equilibrium branch of Proposition 3 is locally asymptotically stable within* Δ_*n*_ *for*

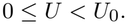

*Proof* At *U* = 0, the Jacobian of the reduced system is upper bidiagonal with eigenvalues

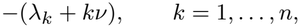

all of which are strictly negative. The damage-free equilibrium is therefore a hyperbolic sink. Proposition 3 gives an equilibrium branch analytic in *U*, and the Jacobian evaluated along that branch depends continuously on *U*. Hence its eigenvalues remain in the open left half-plane for all sufficiently small *U* ≥ 0. □

From the exact no-repair equilibrium, (15), with *d* = *ζ*_*γ*_ − *ζ*_*ρ*_,

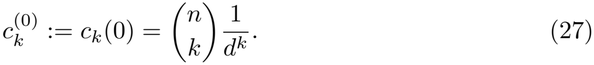

Thus the no-repair coefficients needed below are known explicitly rather than recursively.

### 4.2 Ratio of equilibrium class frequencies with and without repair

For each class with *k* damaged loci, define the ratio

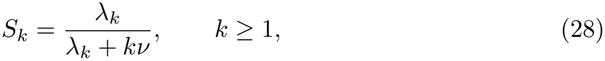

At the reference replacement multiplier *R* = *ε*, class *k* has excess mortality 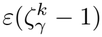 and a shortfall in reproduction 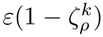 relative to class 0. Their sum is *λ*_*k*_. Repair moves individuals out of class *k* at rate *kν*, which gives the denominator in (28) when the leading class balance is solved.

In particular, 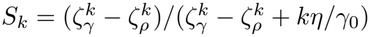.

Since 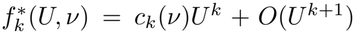 and 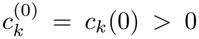, the ratio of class frequencies with and without repair tends to the following quantity as *U* ↓ 0:

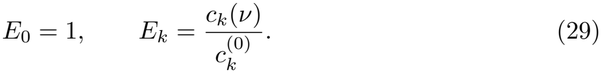

#### Theorem 1

(Effect of repair on equilibrium class frequencies) *For each fixed class k* ∈ {1, …, *n*},

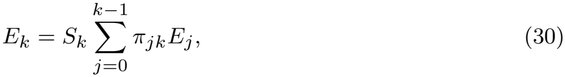

*where*

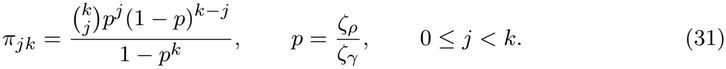

*The coefficients π*_*jk*_ *are positive and sum to one. Equivalently, if J* ~ Binomial(*k, p*), *then*

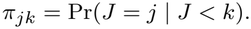

*Thus, among births into class k from lower classes, π*_*jk*_ *is the fraction supplied by class-j parents at leading order without repair. These fractions are independent of n whenever n* ≥ *k. Since E*_0_ = 1 *and the recursion* (30) *depends on n only through these weights, the leading class-frequency ratio E*_*k*_ *is likewise independent of n*.

*Moreover*,

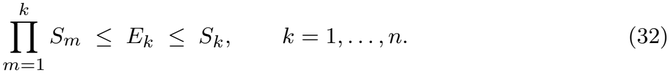

*If ν >* 0 *and k* ≥ 2, *both inequalities are strict:*

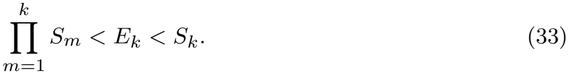

*For each fixed k* ≥ 1, *the leading class-frequency ratio E*_*k*_ (*ν*) *is strictly decreasing in ν* ≥ 0, *with E*_*k*_ (0) = 1. *Finally, the equilibrium demographic load contributed by class k satisfies*

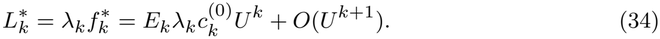

*Proof* From Proposition 3,

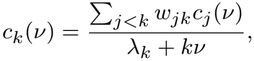

whereas at *ν* = 0,

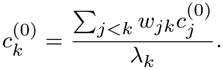

Dividing the two expressions and using 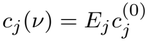 gives

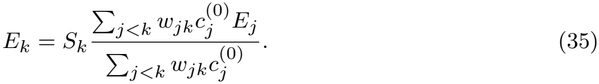

The exact no-repair coefficient (27) gives

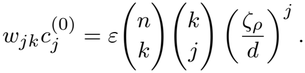

The factor 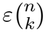 cancels from (35). Since *d* = *ζ*_*γ*_ − *ζ*_*ρ*_, normalization over *j < k* gives

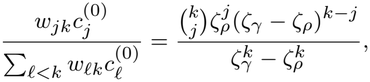

which is precisely (31) after writing *p* = *ζ*_*ρ*_*/ζ*_*γ*_. This proves (30) and also shows that the parental-class weights, and therefore *E*_*k*_, are independent of *n* for every *n* ≥ *k*.

It remains to establish the bounds. For *k* = 1, only *j* = 0 contributes, so *E*_1_ = *S*_1_. Suppose inductively that

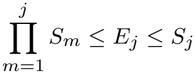

for every *j < k*. Since 0 *< S*_*j*_ ≤ 1, all terms in the weighted average in (30) satisfy *E*_*j*_ ≤ 1, and therefore

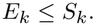

Similarly,

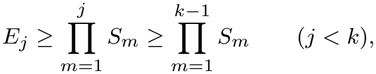

with the empty product equal to one for *j* = 0. Hence

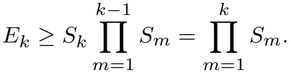

The induction closes, proving (32).

To establish monotonicity, observe that

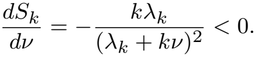

Since the weights *π*_*jk*_ are positive and independent of *ν*, and *E*_0_ = 1, induction in (30) shows that *E*_*k*_ (*ν*) is strictly decreasing for every *k* ≥ 1. At *ν* = 0, all *S*_*k*_ = 1, so the same recursion gives *E*_*k*_ (0) = 1.

Moreover, both inequalities are strict for *k* ≥ 2 and *ν >* 0. Since 0 *< p <* 1, every parental-class weight *π*_*jk*_ is positive. The weight *π*_0*k*_ *>* 0 attaches to *E*_0_ = 1, which strictly exceeds 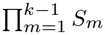 because *S*_*m*_ *<* 1 for *ν >* 0. Hence

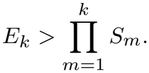

Similarly, *π*_1*k*_ *>* 0 attaches to *E*_1_ = *S*_1_ *<* 1, while all *E*_*j*_ ≤ 1, so the weighted average in (30) is strictly less than one. Therefore

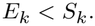

Thus both inequalities in (32) are strict for *k* ≥ 2 and *ν >* 0, which proves (33).

Finally, substituting 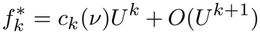 and 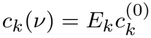 into 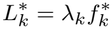 gives (34). □

*Remark* 1 (Refined bounds and the strong-repair limit). For *k* ≥ 2, the recursion (30) and the bounds (32) yield

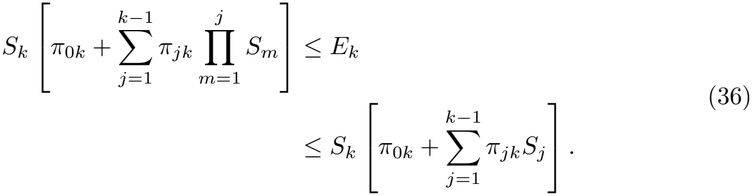

These bounds sharpen the original sandwich and coincide for *k* = 2.

Now let *ν* → ∞ with *n, k*, and the demographic parameters fixed. Since 0 *< E*_*j*_ ≤ *S*_*j*_ → 0 for every *j* ≥ 1, while *E*_0_ = 1, Eq. (30) gives

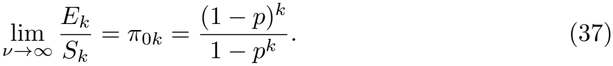

Using *p* = *ζ*_*ρ*_*/ζ*_*γ*_ and 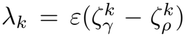, we obtain the more explicit asymptotic relation

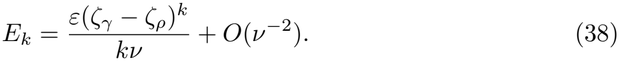

Thus, for *k* ≥ 2 and fixed 0 *< p <* 1, the upper bound *S*_*k*_ remains separated from *E*_*k*_ by a nonzero relative gap in the strong-repair limit. The refined bounds in (36), however, are asymptotically sharp.

The leading contribution comes from damage-free parents whose offspring acquire damage at *k* loci in the same birth. Consequently, *E*_*k*_ = *O*(*ν*^*−*1^), whereas the fully sequential lower bound 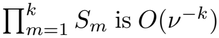. For *k* = 1, the identity *E*_1_ = *S*_1_ continues to hold for every *ν*.

Define the leading contribution of class *k* to the demographic load without repair by

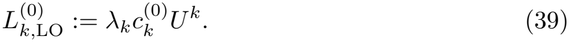

Then (34) can be written as

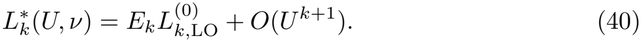

#### 4.2.1 Contribution of class 1 to the demographic load

For *k* = 1, Eq. (30) gives

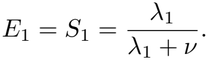

Only class 1 contributes to the term linear in *U* in the demographic load, giving

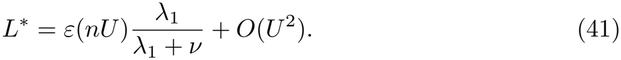

Without repair, the coefficient of *εnU* is one. With repair, this coefficient depends on the class-1 demographic disadvantage through *λ*_1_*/*(*λ*_1_ + *ν*). Since 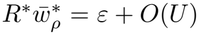, the load per replacement birth is *nUλ*_1_*/*(*λ*_1_ + *ν*) + *O*(*U* ^2^) at fixed *n*. The demographic effects of a damaged locus therefore enter even the normalized load at first order.

For fixed *n*, this is the one-locus result (1) with *U* replaced in the leading term by *nU*, the expected number of newly damaged loci per offspring of a damage-free parent. By contrast, U = 1 − (1 − *U*)^*n*^ is the probability that such an offspring acquires at least one newly damaged locus. Corollary 3 considers the separate limit in which *n* grows and *nU* tends to a finite value.

#### 4.2.2 Parental contributions as *p* = *ζ*_*ρ*_*/ζ*_*γ*_ varies

Equation (31) identifies the parental classes that contribute most to births into class *k* from lower classes without repair. As *p* → 0, *π*_0*k*_ → 1, so

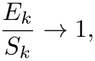

because damage-free parents account for nearly all such births at leading order.

As *p* → 1, *π*_*k−*1,*k*_ → 1, so parents with *k* − 1 damaged loci account for nearly all such births at leading order. For fixed *ν >* 0, this admissible limit also forces *ζ*_*γ*_ −*ζ*_*ρ*_ → 0, so *λ*_*j*_ → 0 and hence *S*_*j*_ → 0. Consequently, concentration of the parental-class weights on *j* = *k* − 1 should not be interpreted as the stronger relative statement 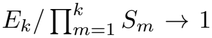; contributions from parents with fewer than *k* − 1 damaged loci can remain comparable to the contribution from successive single-locus gains.

##### Corollary 5

(Positive association between damage states at equilibrium) *Let n* ≥ 2, *fix ν >* 0, *and let X*_*l*_ ∈ {0, 1} *denote the damage state of locus l. At the locally stable equilibrium near U* = 0, *the two-locus linkage disequilibrium coefficient D*_*lm*_ = Cov(*X*_*l*_, *X*_*m*_) *has the following expansion for l* ≠ *m:*

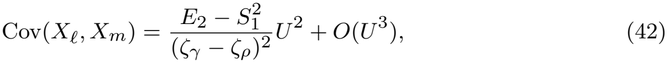

*where*

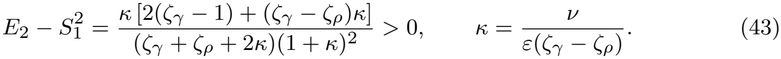

*Since* 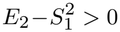, *it follows that* Cov(*X*_*l*_, *X*_*m*_) *>* 0 *for all sufficiently small U >* 0. *Hence, for sufficiently small U >* 0, *the number of damaged loci at equilibrium is overdispersed relative to a binomial distribution with the same marginal damage probability*.

*Proof* For *k* = 2, Eq. (30) gives

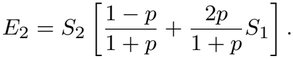

Writing

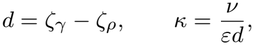

gives

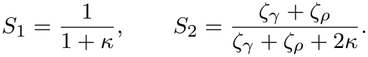

Direct simplification yields (43), which is strictly positive for *ν >* 0 because *ζ*_*γ*_ *>* 1 and *ζ*_*γ*_ *> ζ*_*ρ*_.

To justify the passage from class frequencies to labeled loci, we first show that the equilibrium distribution of damage configurations near *U* = 0 is invariant under relabeling the loci. On the simplex of configuration frequencies, write

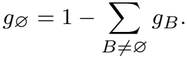

Permuting the locus labels permutes the configuration equations in the same way. At *U* = 0, the damage-free state *g*_∅_ = 1 is an equilibrium. Ordered by number of damaged loci, the Jacobian in the coordinates (*g*_*B*_)_*B*≠∅_ is block upper bidiagonal: repair couples states with *k* + 1 damaged loci to states with *k*, while the diagonal block corresponding to |*B*| = *k* is

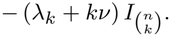

Since *λ*_*k*_ + *kν >* 0, this Jacobian is invertible. The implicit function theorem therefore gives a locally unique equilibrium of the configuration frequencies, *g*\*(*U*), analytic near *U* = 0.

If *σ* ∈ *S*_*n*_ is any permutation of the loci, equivariance implies that *σ* · *g*\*(*U*) is also an equilibrium branch near the damage-free state. Local uniqueness therefore forces

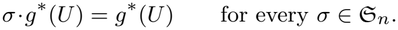

Thus the equilibrium distribution of damage configurations is exchangeable. Summing the configuration frequencies by number of damaged loci gives an equilibrium of the class system, and local uniqueness in Proposition 3 implies that its class frequencies are precisely the 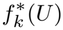 constructed there.

By exchangeability,

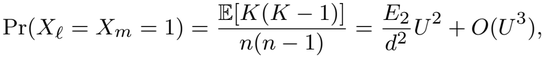

whereas

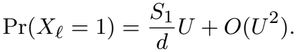

Subtracting the product of the marginals gives (42).

Writing

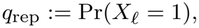

exchangeability gives

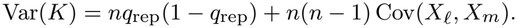

The positive covariance therefore implies overdispersion relative to the matched binomial distribution for sufficiently small *U >* 0. □

### 4.3 Comparison with numerical equilibria

To compare the finite-*U* nonlinear equilibrium with the leading-order class-frequency prediction, define the exact contribution of class *k* to the demographic load without repair at the same *U* by

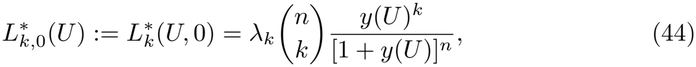

and, for 1 ≤ *k* ≤ *n* and 0 *< U < U*_*c*_, the class-frequency ratio

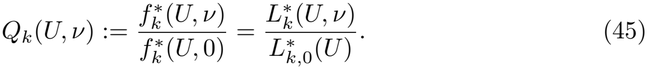

Since

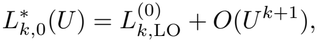

Eq. (40) implies

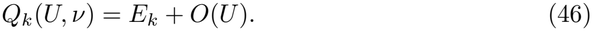

For these classes, the two ratios in (45) agree because the same positive weight *λ*_*k*_ multiplies both class frequencies.

We computed numerical equilibria with *n* = 4, *ε* = 0.5, *ζ*_*ρ*_ = 0.8, *U* = 0.01, *ζ*_*γ*_ ∈ {1.15, 1.30, 1.50}, and *ν* ∈ [0, 1] sampled at 41 equally spaced values. Direct integrations of (8) were performed in R (R Core Team 2024) with the LSODA implementation in the deSolve package (Soetaert et al. 2010) from the damage-free initial condition

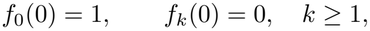

to terminal time *τ*_max_ = 20000, with relative tolerance 10^*−*10^ and absolute tolerance 10^*−*12^. Steady state was assessed by evaluating the right-hand side of the ODE system at the terminal state and requiring

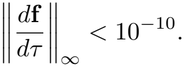

For these parameters, the finite-*U* ratios *Q*_*k*_(*U, ν*) closely follow the leading class-frequency ratios *E*_*k*_ over the full range *ν* ∈ [0, 1] and across the three mortality factors *ζ*_*γ*_ ∈ {1.15, 1.30, 1.50} (Fig. 1). The curves separate as the mortality factor changes.

**Fig. 1.**
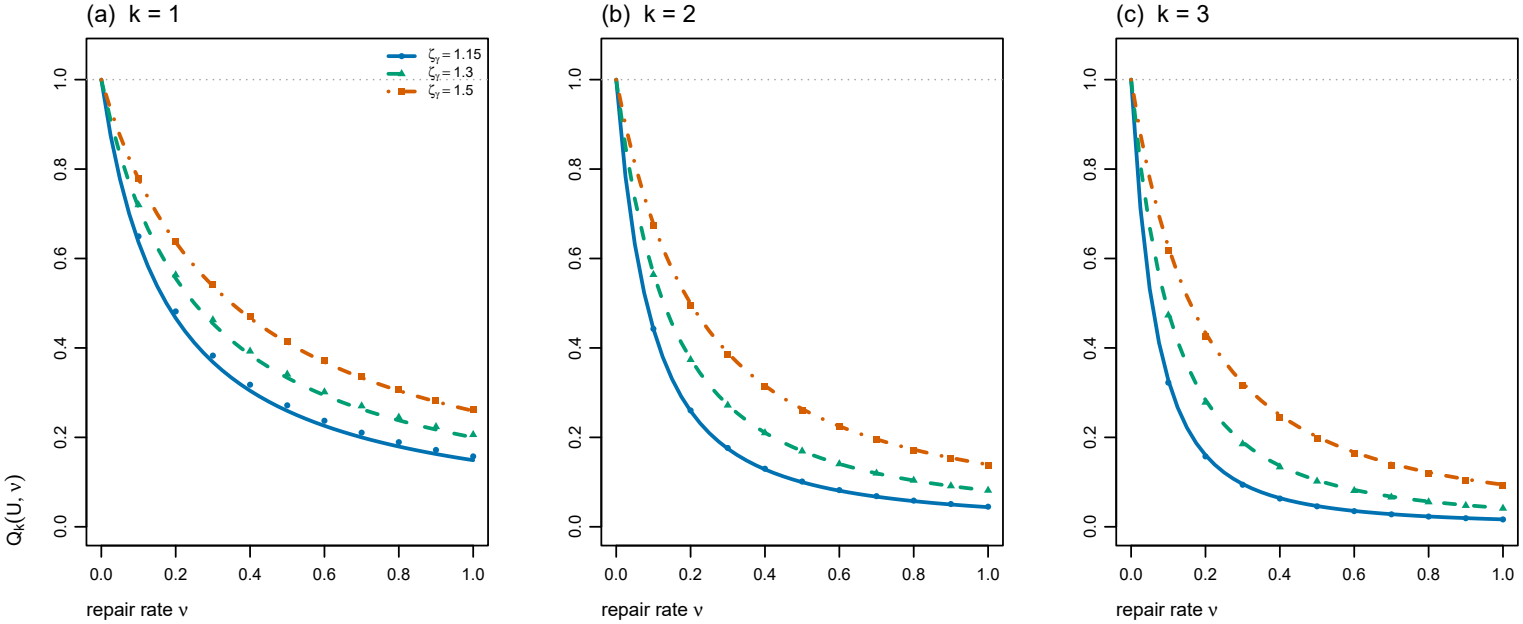
Ratio of equilibrium class frequencies with and without repair for the full nonlinear *n* = 4 system with *ε* = 0.5, *ζ*_*ρ*_ = 0.8, and *U* = 0.01. Panels show the equilibrium class-frequency ratio 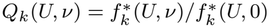 as a function of repair rate *ν* for *k* = 1 (left), *k* = 2 (center), and *k* = 3 (right). Lines show the leading class-frequency ratios *E*_*k*_ for *ζ*_*γ*_ ∈ {1.15, 1.30, 1.50}, distinguished by solid blue, dashed green, and dot-dashed orange lines, respectively. Filled circles, triangles, and squares show the corresponding finite-*U* ratios obtained by direct LSODA integration of the full class-frequency system, with the exact no-repair equilibrium used in the denominator. The light-gray dotted line marks the unrepaired value *Q*_*k*_ = 1. Agreement between the numerical ratios and analytical predictions is consistent with *Q*_*k*_(*U, ν*) = *E*_*k*_ + *O*(*U*).

To test the predicted remainder directly, we fixed the representative parameter values *ζ*_*γ*_ = 1.50 and *ν* = 0.5, repeated the calculation at

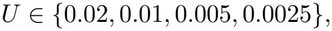

and evaluated

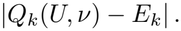

The residual decreased with slope approximately one on a log–log scale for *k* = 1, 2, 3, consistent with the *O*(*U*) remainder in (46) (Supplementary Fig. S1).

As an additional check of the *n*-independence predicted by Theorem 1, we fixed the class *k* = 3 and repeated the nonlinear integration for *n* ∈ {3, 4, 6, 8} at *U* = 0.01. The resulting equilibrium class-frequency ratios lie close to the same analytical curve *E*_3_(*ν*) (Supplementary Fig. S2), consistent with the theorem’s prediction that the leading class-frequency ratio for fixed *k* is independent of *n*.

## 5 Discussion

A population can have many fewer individuals with two damaged loci under repair and still contain more such individuals than predicted from the marginal damage probabilities. These comparisons use different reference populations. The first compares equilibrium frequencies at the same damage input with and without repair. The second asks how often damage at two loci would coincide if they were independent in the population with repair.

Theorem 1 answers the first question for every class *k*. In the small-*U* equilibrium balance, each class reached through new damage contributes the factor *S*_*j*_ = *λ*_*j*_*/*(*λ*_*j*_ + *jν*). A sequence of births adding one damaged locus at a time includes all factors from *S*_1_ to *S*_*k*_. A birth that takes the offspring directly from a damage-free parent to class *k* includes only *S*_*k*_. For *k* ≥ 2 and *ν >* 0 both routes contribute, so the frequency ratio to leading order lies strictly between 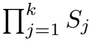 and *S*_*k*_. The weights *π*_*jk*_ give the fraction of the leading no-repair influx into class *k* attributable to parents in class *j < k*.

As *ν* → ∞, each *S*_*j*_ → 0, and hence *E*_*k*_ → 0 for every fixed damage class. The ordering of the leading class-frequency ratios is parameter-dependent rather than universal.

For example, at *ε* = 0.5, *ζ*_*ρ*_ = 0.8, *ζ*_*γ*_ = 2.0, and *ν* = 0.5, Eq. (30) gives (*E*_1_, *E*_2_, *E*_3_, *E*_4_) = (0.5455, 0.4640, 0.4464, 0.4468),

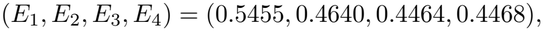

so *E*_4_ *> E*_3_. With *ζ*_*γ*_ = 3.0 and *ν* = 0.1, the sequence becomes

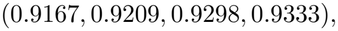

which is strictly increasing.

Increasing the mortality factor at fixed values of the other parameters increases the net disadvantage *λ*_*k*_ relative to the total repair rate *kν* in class *k*, while also shifting the parental-class weights toward damage-free parents. Both effects can bring the frequency ratio closer to one.

### 5.1 Positive association between damage states at equilibrium

Without repair, a parent remains in its damage class until death. At equilibrium its expected lifetime number of offspring is *R*\**ρ*_*k*_*/γ*_*k*_, proportional to (*ζ*_*ρ*_*/ζ*_*γ*_)^*k*^. Both reproductive output and transmission across loci factorize. More explicitly, the no-repair balance for the frequency of configuration *B* divides each parental birth contribution by the death rate *γ*_|*B*|_ of its offspring class. The parental birth weight, each transmission probability and this inverse death rate are all products of single-locus factors up to a common constant. Corollary 2 gives the resulting Bernoulli product equilibrium when 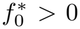. With repair, individuals also enter and leave each class between births. For two specified loci, let *p*_*l*_ and *p*_*m*_ be their marginal damage probabilities and *P*_11_ the probability that both are damaged. The covariance *P*_11_ − *p*_*l*_*p*_*m*_ has the same form as the unnormalized two-locus disequilibrium coefficient *D* in population genetics (Slatkin 2008). At the locally stable equilibrium for fixed *ν >* 0, Corollary 5 gives

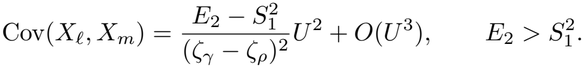

For sufficiently small *U >* 0, the two loci are therefore damaged together more often than their marginal frequencies predict. The number of damaged loci has greater variance than a binomial count with the same mean. Independent repair alone preserves independence if the loci start independently damaged. A locus initially damaged with probability *q* is damaged at time *τ* with probability *qe*^*−ντ*^, independently of the other loci. The two routes into class 2 show how inheritance at birth enters this result. Since *π*_02_ + *π*_12_ = 1, Theorem 1 gives the exact decomposition

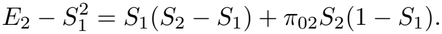

The first term compares successive single-locus gains with the product of the marginal factors. Its sign is that of *λ*_2_ − 2*λ*_1_ = *λ*_1_(*ζ*_*γ*_ + *ζ*_*ρ*_ − 2) for *ν >* 0. Births that add two damaged loci at once bypass class 1 and contribute the positive second term. For example, at *ζ*_*ρ*_ = 0.8 and *ζ*_*γ*_ = 1.15 in Fig. 1, the first term is negative, yet the sum is positive by (43).

### 5.2 Repair beyond the no-repair threshold

Without repair, an equilibrium containing damage-free individuals exists exactly when *U < U*_*c*_ (Proposition 1). At and above *U*_*c*_, every individual at equilibrium carries damage at all *n* loci (Proposition 2). An equilibrium exists for every *U* and *ν*. To see this, write *F* for the right-hand side of (8) and choose 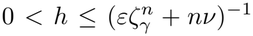. The map *f* ↦ *f* + *hF* (*f*) preserves the sum of the frequencies and maps the simplex into itself, since total outflow from class *k* is at most 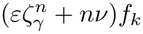. Brouwer’s fixed-point theorem therefore gives an *f* * with *F* (*f* *) = 0.

With positive repair, every equilibrium must contain damage-free individuals. Indeed, if 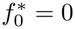, the class-0 balance forces 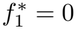, and successive class balances force all frequencies to vanish, contradicting normalization.

Numerically, for *n* = 4, *ε* = 0.5, *ζ*_*ρ*_ = 0.8, and *ζ*_*γ*_ = 1.3, so that *U*_*c*_ = 0.3846, we obtain 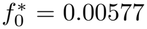 and 0.18626 at *U* = 0.5 for *ν* = 0.05 and 0.3, respectively. Even at *U* = 0.9, the corresponding frequencies remain positive: 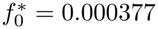 and 0.07050.

Thus repair removes the boundary equilibrium responsible for this error threshold. In particular, 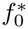 remains positive at any equilibrium even for *U* ≥ *U*_*c*_. The regularity of the repaired equilibrium as *U* crosses *U*_*c*_, and its global attraction, remain open.

### 5.3 Biological interpretation and scope

An observation that could be compared with the model is the joint frequency of two persistent, repairable damage states in a population of constant size. For a pair of equivalent loci, scoring the four joint states would allow the observed frequency of doubly affected individuals to be compared with the product of the two marginal frequencies. The predicted excess applies at sufficiently low damage input and fixed positive repair. A positive association on its own would not identify repair as its cause.

A lesion can persist through cell division and give rise to a stable sequence mutation in a descendant (Aitken et al. 2020; Spencer Chapman et al. 2025). Models of multistage carcinogenesis track changes that contribute to tumor initiation (Armitage and Doll 1954; Knudson 1971; Foo et al. 2014). Our calculation tracks reversible damage up to the time of observation. Estimating the incidence of driver mutations would require an additional transition describing the formation of a stable sequence mutation from a lesion.

The calculation assumes identical loci, multiplicative effects on potential reproduction and mortality, and a common per-locus repair rate. With locus-specific repair rates, two individuals carrying the same number of damaged loci may have different total rates of repair. Class frequencies alone would then be insufficient, and the identities of the damaged loci would matter (Waxman and Welch 2003). Likewise, the replacement rule assumes that a parent samples the same opportunities for reproduction regardless of its location. If only neighboring cells can replace a loss, parental contributions will also depend on the spatial arrangement of cell types.

### 5.4 Limits of the approximation at low damage input

The expansion of the equilibrium class frequencies treats *ν* as fixed as *U* → 0. A related regime arises when the per-locus repair rate varies with *U, ν* = *θU*, for fixed *θ* ≥ 0. In this case, the flux out of class *k* due to repair enters at order *U*^*k*+1^ rather than at the leading order *U*^*k*^. Consequently, for fixed *n*, the equilibrium demographic load satisfies

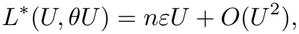

consistent with the corresponding result *L*\* = *εU* + *O*(*U* ^2^) established in the model allowing at most one new lesion per birth (Hardisty 2026). The first repair-dependent corrections in this scaling enter at higher order in *U*. Physiological costs of reducing mutation have been discussed in the mutation-rate evolution literature (Sniegowski et al. 2000); here such costs are deliberately excluded from the state-restoration process. Incorporating such costs directly into reproduction or mortality would be a natural extension, and would change the replacement multiplier derived in Section 2.

In the no-repair model, the many-locus limit *n* → ∞, *U* → 0, with *nU* → Θ produces the Poisson equilibrium of Corollary 3. With repair, Theorem 1 shows that for every fixed class *k*, the parental-class weights without repair and the leading class-frequency ratio *E*_*k*_ are already independent of *n* for all *n* ≥ *k*. Thus increasing the total number of available loci changes the abundance of a fixed damage class through the factor 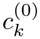, while leaving its leading class-frequency ratio *E*_*k*_ unchanged.

The many-locus limit requires particular care because the fixed-*n* expansion in *U* is not uniform in the number of loci. Indeed, even without repair, Corollary 2 gives

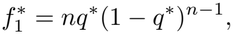

and therefore, under *U* = Θ*/n*,

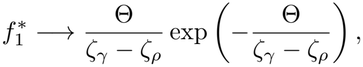

rather than the expression Θ*/*(*ζ*_*γ*_ − *ζ*_*ρ*_) obtained by retaining only the leading fixed-*n* term.

With repair, the same issue prevents the *n*-independence of *E*_*k*_ from establishing a many-locus limit for the equilibrium with repair. For example, at *ε* = 0.5, *ζ*_*ρ*_ = 0.8, *ζ*_*γ*_ = 1.3, *ν* = 0.4, and *n* = 32, the ratio of the numerically computed 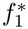 to *E*_1_Θ*/*(*ζ*_*γ*_ − *ζ*_*ρ*_) is 0.882, 0.959, and 0.987 for Θ = 0.12, 0.04, and 0.012, respectively.

These observations show why the fixed-*n* expansion of the class frequencies does not by itself determine the many-locus limit with repair. Establishing the existence and form of that limiting distribution requires a separate analysis.

Finally, the present results concern equilibrium under a constant per-locus probability of new damage at birth and constant per-locus repair rate. The local stability result established above is confined to the equilibrium near *U* = 0; global attraction and stability farther from *U* = 0 remain open. Extending the class-frequency analysis to time-dependent damage probabilities or repair rates, or to damage accumulation over a finite tissue lifespan, would connect the equilibrium theory developed here to transient exposure histories and age-dependent multi-hit processes. Temporal variation in mutation itself has recently been considered in mutation-rate modifier models (Heinrich-Mora and Feldman 2026), and the equilibrium calculations here provide a reference for comparisons across repair schedules.

## Acknowledgements

The author thanks Fred Adler and Jon Seger for many helpful discussions on population genetics and mathematical modeling.

The author used Claude Opus 5.5 and Claude Fable 5.2 (Anthropic) and ChatGPT, including ChatGPT Astra 6.2 (OpenAI), for editorial review and mathematical exposition. ChatGPT helped draft the description of vacancy replacement and per-locus repair in Section 2. During the final review on December 11, 2026, ChatGPT drafted the equilibrium-existence argument in Section 5.2, checked the covariance coefficient in Corollary 5, and recalculated selected numerical examples. The author directed the revisions, reviewed the suggested wording, selected the material to include, and takes responsibility for the manuscript.

## Statements and Declarations

### Data availability

No external datasets were used in this study. Numerical results reported in this article were generated from the mathematical model described in the manuscript.

### Code availability

The R script for Figure 1 and Supplementary Figures S1 and S2 is available in the Priceeqn1/Rdiffeqnscripts repository on GitHub (figure-generation script, version 5).

### Author contributions

The author conceived the study, developed the mathematical model, performed the analytical and numerical work, and wrote the manuscript.

### Ethics approval

Not applicable.

### Consent to participate

Not applicable.

### Consent for publication

Not applicable.

### Materials availability

Not applicable.

## References

Aitken, S.J., Anderson, C.J., Connor, F., Pich, O., Sundaram, V., Feig, C., et al.: Pervasive lesion segregation shapes cancer genome evolution. Nature 583, 265–270 (2020) 10.1038/s41586-020-2435-1

Armitage, P., Doll, R.: The age distribution of cancer and a multi-stage theory of carcinogenesis. British Journal of Cancer 8, 1–12 (1954) 10.1038/bjc.1954.1

Baake, E., Wagner, H.: Mutation–selection models solved exactly with methods of statistical mechanics. Genetical Research 78, 93–117 (2001) 10.1017/S0016672301005110

Bürger, R., Hofbauer, J.: Mutation load and mutation–selection balance in quantitative genetic traits. Journal of Mathematical Biology 32, 193–218 (1994) 10.1007/BF00163878

Charlesworth, B.: Mutation–selection balance and the evolutionary advantage of sex and recombination. Genetical Research 55, 199–221 (1990) 10.1017/S0016672300025532

Chatterjee, N., Walker, G.C.: Mechanisms of DNA damage, repair, and mutagenesis. Environmental and Molecular Mutagenesis 58, 235–263 (2017) 10.1002/em.22087

Crow, J.F.: Genetic loads and the cost of natural selection. In: Kojima, K.-I. (ed.) Mathematical Topics in Population Genetics, pp. 128–177. Springer, Berlin (1970). 10.1007/978-3-642-46244-3_5

Foo, J., Leder, K., Ryser, M.D.: Multifocality and recurrence risk: A quantitative model of field cancerization. Journal of Theoretical Biology 355, 170–184 (2014) 10.1016/j.jtbi.2014.02.042

Haigh, J.: The accumulation of deleterious genes in a population—Muller’s ratchet. Theoretical Population Biology 14, 251–267 (1978) 10.1016/0040-5809(78)90027-8

Haldane, J.B.S.: The effect of variation of fitness. The American Naturalist 71, 337–349 (1937) 10.1086/280722

Hardisty, B.: Homeostatic Turnover, Repair, and the Demographic Form of Haldane’s Principle. bioRxiv preprint (2026). 10.64898/2026.09.20.753009

Heinrich-Mora, E., Feldman, M.W.: Evolution under stochastic transmission: Mutation-rate modifiers. Theoretical Population Biology 168, 65–78 (2026) 10.1016/j.tpb.2026.02.003

Hermisson, J., Redner, O., Wagner, H., Baake, E.: Mutation–selection balance: Ancestry, load, and maximum principle. Theoretical Population Biology 62, 9–46 (2002) 10.1006/tpbi.2002.1582

Johnson, T.: The approach to mutation–selection balance in an infinite asexual population, and the evolution of mutation rates. Proceedings of the Royal Society of London B 266, 2389–2397 (1999) 10.1098/rspb.1999.0936

Kaveh, K., Komarova, N.L., Kohandel, M.: The duality of spatial death–birth and birth–death processes and limitations of the isothermal theorem. Royal Society Open Science 2(4), 140465 (2015) 10.1098/rsos.140465

Kimura, M., Maruyama, T.: The mutational load with epistatic gene interactions in 27 fitness. Genetics 54, 1337–1351 (1966) 10.1093/genetics/54.6.1337

Knudson, A.G.: Mutation and cancer: Statistical study of retinoblastoma. Proceedings of the National Academy of Sciences of the United States of America 68, 820–823 (1971) 10.1073/pnas.68.4.820

Lindahl, T.: Instability and decay of the primary structure of DNA. Nature 362, 709–715 (1993) 10.1038/362709a0

Mesa, K.R., Kawaguchi, K., Cockburn, K., Gonzalez, D., Boucher, J., Xin, T., Klein, A.M., Greco, V.: Homeostatic epidermal stem cell self-renewal is driven by local differentiation. Cell Stem Cell 23, 677–686 (2018) 10.1016/j.stem.2018.09.005

R Core Team: R: A Language and Environment for Statistical Computing. R Foundation for Statistical Computing, Vienna, Austria (2024). https://www.R-project.org/

Slatkin, M.: Linkage disequilibrium—understanding the evolutionary past and mapping the medical future. Nature Reviews Genetics 9(6), 477–485 (2008) 10.1038/nrg2361

Sniegowski, P.D., Gerrish, P.J., Johnson, T., Shaver, A.: The evolution of mutation rates: Separating causes from consequences. BioEssays 22, 1057–1066 (2000) 10.1002/1521-1878(200012)22:12⟨1057::AID-BIES3⟩3.0.CO;2-W

Soetaert, K., Petzoldt, T., Setzer, R.W.: Solving differential equations in R: Package deSolve. Journal of Statistical Software 33(9), 1–25 (2010) 10.18637/jss.v033.i09

Spencer Chapman, M., Mitchell, E., Yoshida, K., Williams, N., Fabre, M.A., Ranzoni, A.M., Robinson, P.S., Kregar, L.D., Wilk, M., Boettcher, S., Mahbubani, K., Saeb Parsy, K., Gowers, K.H.C., Janes, S.M., Ng, S.W.K., Hoare, M., Green, A.R., Vassiliou, G.S., Cvejic, A., Manz, M.G., Laurenti, E., Martincorena, I., Stratton, M.R., Nangalia, J., Coorens, T.H.H., Campbell, P.J.: Prolonged persistence of mutagenic DNA lesions in somatic cells. Nature 638(8051), 729–738 (2025) 10.1038/s41586-024-08423-8

Waxman, D., Welch, J.: Non-equivalent loci and mutation–selection balance. Theoretical Population Biology 63, 339–345 (2003) 10.1016/S0040-5809(03)00011-X

